# Somatic mtDNA Mutations and Selection across Vertebrate Peripheral Blood Mononuclear Cells at Single-Cell Resolution

**DOI:** 10.64898/2026.11.29.769945

**Authors:** Yueming Li, Yiheng Li, Di Zhang, Jin Xu

## Abstract

Somatic mitochondrial DNA (mtDNA) mutations arise and accumulate through intrinsic biochemical processes, but how their patterns vary across immune cell types and vertebrate species remains unclear. Here, we analyzed single-cell ATAC-seq data from 80,245 peripheral blood immune cells across seven vertebrate species and identified 1,469 putative somatic mtDNA variants. Mutational spectra showed a broadly conserved pattern across species. Deamination-associated substitutions predominated, while the proportion of reactive oxygen species (ROS)-associated substitutions varied among species. Most mutations were observed at low heteroplasmy, but some reached high variant allele frequencies (VAFs) or were shared among many cells. Lymphoid cells generally had higher mtDNA abundance than monocytes. However, their mean mutational burden was lower in all four endothermic species and higher in all three ectothermic species. Comparisons of heteroplasmy distributions further suggest that the mutational patterns associated with an mtDNA genetic bottleneck previously identified in human lymphocytes may also occur in other mammals. In several species, dN/dS decreased with increasing heteroplasmy, suggesting potential selective constraints on mtDNA variants at higher frequencies. Together, our findings reveal conserved features of mitochondrial mutagenesis alongside differences in the processes that may shape mtDNA mutation accumulation across vertebrate immune systems.

## Introduction

Mitochondria are indispensable for cellular energy production, supplying ATP through oxidative phosphorylation (OXPHOS). The mitochondrial genome (mtDNA) encodes core subunits of the respiratory chain as well as the RNA components required for mitochondrial translation (Anderson et al. 1981). Pathogenic variants in mtDNA can cause a broad spectrum of inherited mitochondrial disorders, often affecting multiple organ systems (Stewart and Chinnery 2015; Gorman et al. 2016). The accumulation of mtDNA mutations has also been linked to aging, degenerative disorders, and a range of metabolic and immune-related diseases (Beckley et al. 2022; An et al. 2024; Bond et al. 2025; Green et al. 2025; Marques et al. 2025). Together, these observations highlight the importance of understanding how mitochondrial genome integrity is maintained.

Unlike the diploid nuclear genome, mtDNA is present in hundreds to thousands of copies per cell (Lawless et al. 2020; Gupta et al. 2023). Mutant and wild-type mtDNA molecules can therefore coexist within a single cell, a state known as heteroplasmy (Guo et al. 2023). Somatic mtDNA mutations may arise and persist at low heteroplasmy levels, without affecting cellular fitness until their mutant load exceeds a functional threshold (Rossignol et al. 2003; Stewart and Chinnery 2015). Because mtDNA encodes components essential for oxidative phosphorylation, variants that impair mitochondrial function and reduce cellular fitness are expected to be subject to selective constraint (Stewart et al. 2008; Sanchez-Contreras et al. 2023). Differences in bioenergetic demands among cell types may influence both the threshold for mitochondrial dysfunction and the selective pressures acting on deleterious variants. How do these differences shape the landscape of somatic mtDNA heteroplasmy across cell types?

Peripheral immune cells provide a particularly informative system to address this question, as they comprise multiple lineages that coexist within the same tissue environment yet differ substantially in functional and metabolic demand. Mitochondrial metabolism plays a central role in regulating immune cell activation and differentiation (Buck et al. 2016). Importantly, a developmental bottleneck of mtDNA has been demonstrated during human lymphocyte differentiation, leading to lineage-specific reshaping of heteroplasmy (Tang et al. 2022). This finding suggests that mtDNA population dynamics can differ among immune lineages.

Vertebrate lineages, including mammals, birds, reptiles and fishes, differ considerably in metabolic rate, lifespan and immune system organization (Gillooly et al. 2001; Flajnik and Kasahara 2010). These differences may influence both the accumulation of somatic mtDNA mutations and the selective pressures acting on them. Vertebrates nevertheless share many features of mtDNA replication and genome organization. Comparisons across distantly related vertebrates can therefore help identify which patterns of somatic mtDNA heteroplasmy are conserved and which vary across species or cell types.

Recent advances in single-cell genomics have made it possible to study the landscape of somatic mtDNA mosaicism within tissues (Ludwig et al. 2019; Lareau et al. 2021; An et al. 2024; Weng et al. 2024). Other studies have characterized mtDNA mutation spectra and age-associated accumulation across tissues and species (Serrano et al. 2024; Wang et al. 2025; Gupta et al. 2026). However, these investigations have largely focused on individual species or closely related groups. It therefore remains unclear how broadly mitochondrial mutational spectra are conserved, or whether immune lineages show similar patterns of heteroplasmy and mutational burden across species. Consequently, a single-cell resolution comparative framework is needed to help address these questions.

Here, we leverage mitochondrial single-cell Assay for Transposase-Accessible Chromatin sequencing (mtscATAC-seq) datasets from seven vertebrate species to systematically profile somatic mtDNA mutations in peripheral immune cells. By comparing mutational spectra, genomic distributions, heteroplasmy, lineage-resolved mutational burden and dN/dS, we address three questions: (i) to what extent mitochondrial mutational processes are conserved across vertebrates; (ii) how mtDNA mutations vary across genomic regions, heteroplasmy levels and immune cell lineages; and (iii) what factors may shape these patterns of somatic mtDNA variation.

## Results

### Conserved predominance of deamination-associated mtDNA mutational patterns across vertebrate immune cells

To characterize somatic mitochondrial DNA (mtDNA) mutation profiles at single-cell resolution across vertebrates, we collected peripheral blood mononuclear cells (PBMCs) from six species: mouse and rat (mammals), chicken (bird), cobra (reptile), sturgeon (ray-finned fish) and stingray (cartilaginous fish). We used a modified 10x Genomics single-cell ATAC-seq protocol to obtain mtDNA sequence data and chromatin accessibility profiles from the same cells (Fig. 1a). We analyzed these data alongside a previously published human PBMC dataset (Lareau et al. 2021). After quality control, we retained 80,245 cells across the seven species (Supplementary Table 1). We identified major immune cell populations, including B cells, T cells, natural killer (NK) cells and monocytes, using chromatin accessibility profiles and ATAC-seq-derived gene activity scores for selected marker genes (Supplementary Table 2). The resolution of immune cell subtypes varied across species (Fig. 1b and Supplementary Fig. 1). Together, these datasets encompass diverse immune cell types and seven vertebrate species spanning major evolutionary lineages (Supplementary Fig. 2a).

**Figure 1.**
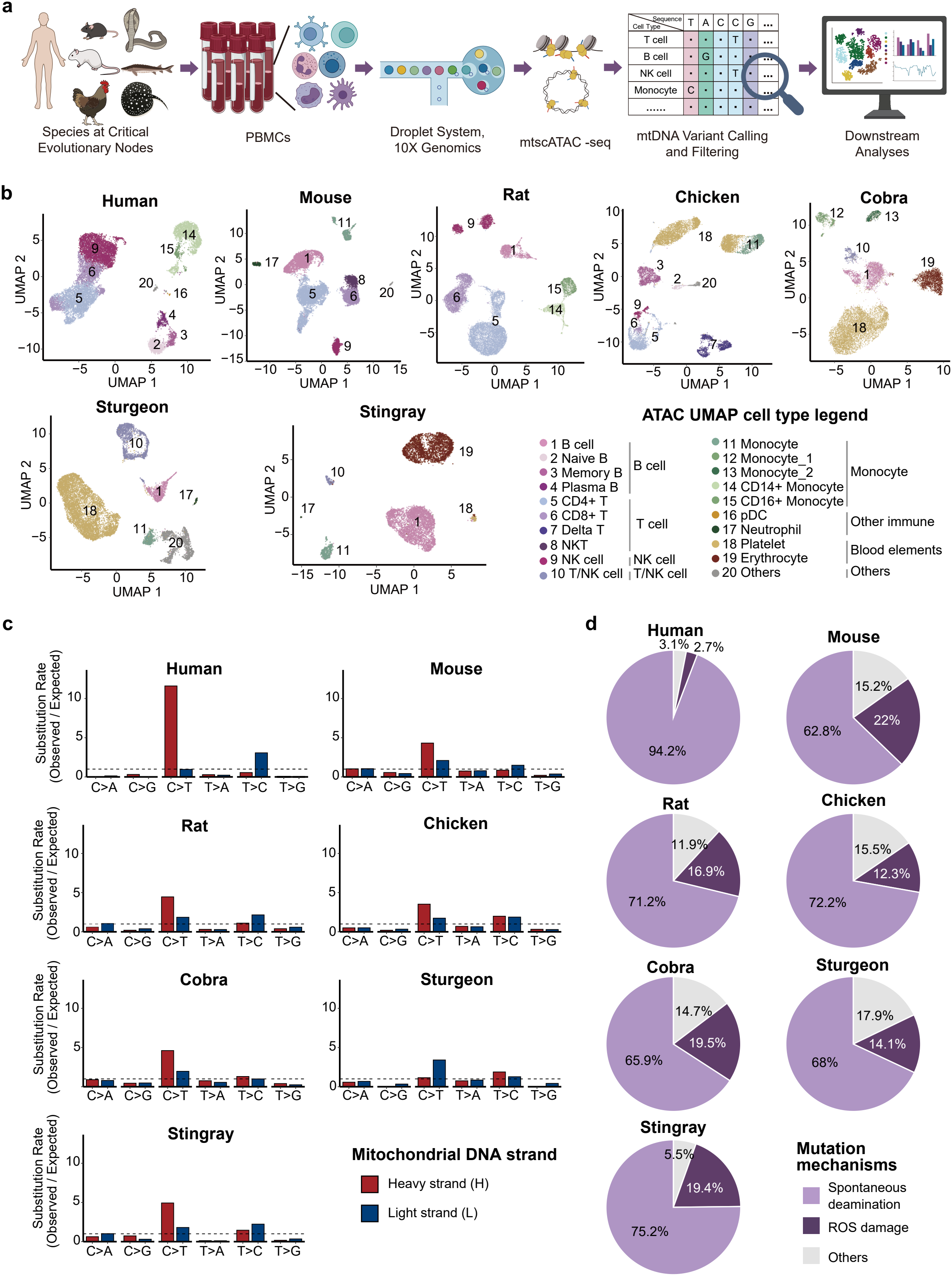
Cross-species profiling of somatic mtDNA mutational landscape in vertebrate immune cells. (a) Overview of the study design and analytical workflow. Single-cell ATAC-seq datasets from peripheral blood mononuclear cells (PBMCs) of seven vertebrate species were used to characterize somatic mtDNA mutations. Human data were obtained from a previously published study, whereas datasets from the other six species were generated in-house. (b) UMAP representations of single-cell chromatin accessibility profiles across the seven species. Cells are colored by annotated cell type, with numerical labels corresponding to the cell-type legend. (c) Strand-specific mtDNA substitution spectra across seven vertebrate species. Observed-to-expected substitution ratios are shown for six substitution classes, separately for the heavy (H) and light (L) strands. The dashed horizontal line indicates the expected substitution frequency (observed/expected = 1). (d) Relative composition of mutational categories. Substitutions were grouped into deamination-associated (C>T and T>C), reactive oxygen species (ROS)-associated (C>A and C>G), and other (T>A and T>G) categories, including their complementary substitutions. Percentages indicate the relative proportions of these categories within each species.

Reads mapped to the mitochondrial genome were further processed with a customized mgatk-based pipeline that filtered low-quality alignments and excluded potential contributions from nuclear mitochondrial DNA segments (NUMTs) (Supplementary Fig. 2b). To assess how somatic variant detection sensitivity varied across species, we examined per-cell mtDNA sequencing depth and coverage across the mitochondrial genome. Median per-cell mtDNA sequencing depth ranged from 14.6× in rat to 23.9× in human (Supplementary Fig. 2c). The proportion of mitochondrial genome positions meeting the minimum coverage requirement for variant calling ranged from 50.4% to 97.4% across species (Supplementary Fig. 2d). These metrics provided a basis for interpreting cross-species differences in variant detection, particularly at low heteroplasmy.

We identified mtDNA variants at single-cell resolution and applied a series of filters to exclude sequencing artifacts and germline variants (Supplementary Fig. 2b and Methods). A total of 1,469 putative somatic mtDNA variants across the seven species were retained after filtering (Supplementary Fig. 2e and Supplementary Table 3). The number of detected variants ranged from 29 in sturgeon to 438 in humans, with the human dataset accounting for approximately 30% of the total. The higher somatic variant count in human was consistent with the expectation that somatic mtDNA mutations accumulate with age.

We next characterized the strand-specific spectra of somatic mtDNA mutations across the seven species using observed-to-expected substitution ratios for each substitution class (Fig. 1c). Overall, transitions predominated in all seven species, with C>T (G>A) and T>C (A>G) substitutions occurring more often than expected. C>T substitutions were enriched on the heavy strand and T>C substitutions on the light strand, consistent with the strand asymmetry previously reported in human mtDNA (Kennedy et al. 2013). This pattern is consistent with replication-associated deamination of cytosine and adenine, as light-strand T>C corresponds to heavy-strand A>G. Sturgeon showed the opposite direction of C>T strand bias, although the small number of variants detected in this species (29 across all substitution classes) limits confidence in that estimate.

In addition to deamination, oxidative DNA damage caused by reactive oxygen species (ROS) can contribute to mutagenesis. To infer which processes drive somatic mtDNA mutagenesis and assess their relative contributions, we pooled complementary substitutions across strands and quantified the proportion of the normalized mutational spectrum represented by each substitution class (Fig. 1d). C>T and T>C transitions, which are consistent with base deamination, together accounted for 62.8–94.2% of the spectrum across the seven species. Their predominance suggests that deamination is a major contributor to somatic mtDNA mutagenesis in these species. Notably, C>A and C>G transversions, which may arise from ROS-mediated DNA damage, together accounted for only 2.7% of the human spectrum, compared with 12.3–22.0% in the other six species. This pattern suggests a smaller relative contribution of oxidative damage to the human mtDNA mutational spectrum.

Together, our single-cell comparison across vertebrate species reveals a conserved mutational signature in somatic mtDNA, characterized by the predominance of deamination-associated transitions and an overall pattern of strand asymmetry consistent with replication-associated deamination.

### Low frequency and limited cellular prevalence of somatic mtDNA variants

Having examined the major sources of somatic mtDNA mutations across vertebrates, we next investigated how these mutations accumulate within and across cells. To address this question, we examined the genomic positions, variant allele frequencies (VAFs) and cellular prevalence of mutations retained after quality filtering.

Across the seven species, mutations were distributed throughout the mitochondrial genome, with 97.4% (1,431 of 1,469) of the variants exhibiting a mean VAF below 0.2. Only 0.14% (2 of 1,469) reached a mean VAF above 0.3 and were detected in more than 100 cells (Fig. 2a–g). The genomic distribution of somatic mtDNA mutations may be shaped by both mutational processes and selective constraints. Most mutations may have arisen relatively recently and had limited time to accumulate. As described above, single-stranded DNA exposed during mtDNA replication is susceptible to spontaneous deamination. In particular, the D-loop structure in the non-coding control region allows part of the heavy strand to remain single-stranded for extended periods, potentially making this region more susceptible to mutations (Sanchez-Contreras et al. 2021). Meanwhile, differences in the functional consequences of mutations may also affect their accumulation across genomic regions.

**Figure 2.**
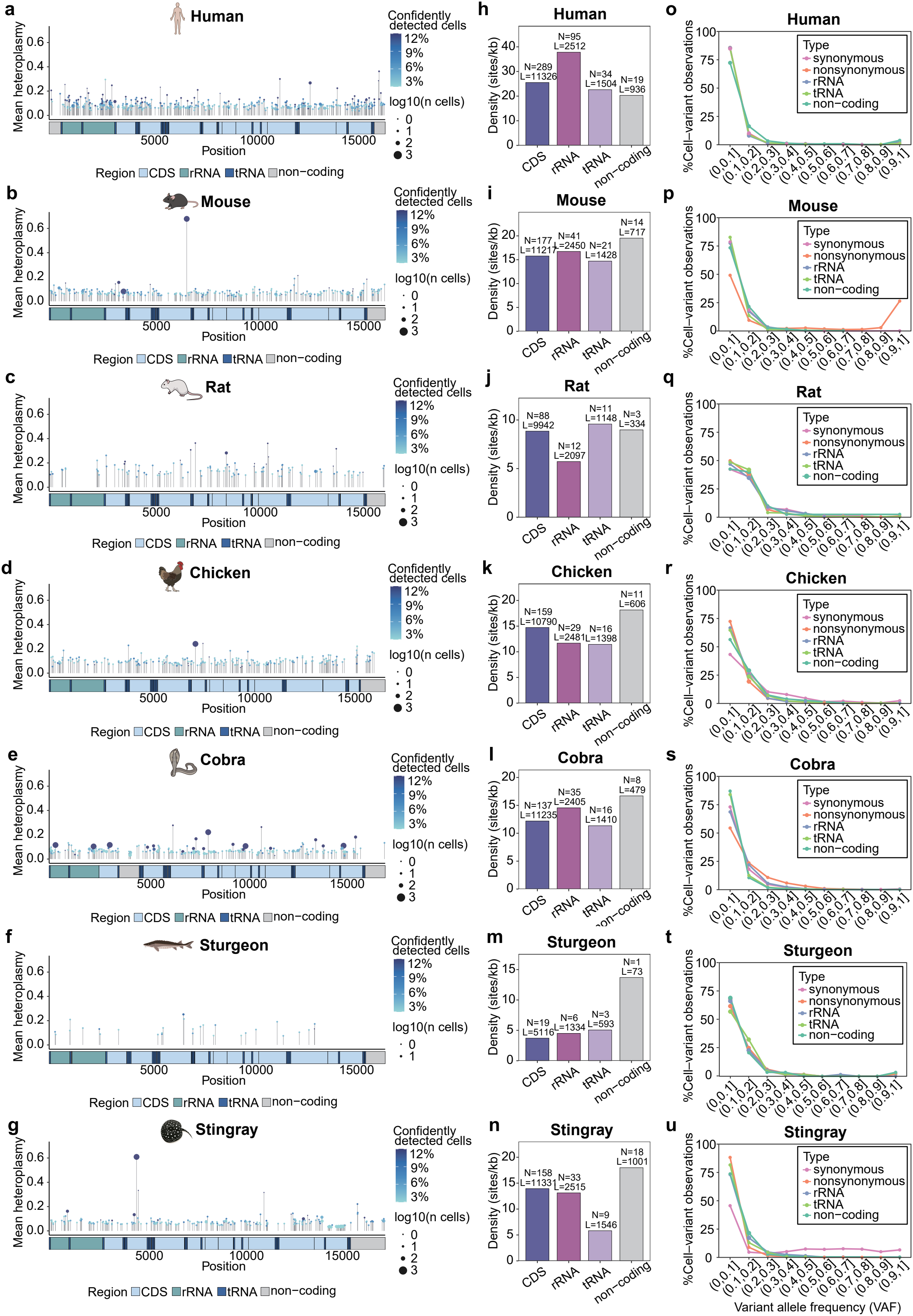
Genome-wide distribution and heteroplasmy of somatic mtDNA mutations across vertebrates. (a–g) Genome-wide distribution of somatic mtDNA mutations in the seven species. Lollipop plots show the genomic position and mean variant allele frequency (VAF) of each mutation. Point size represents the number of carrier cells (log₁₀ scale), and color indicates the percentage of cells in which the mutation was confidently detected. Mitochondrial genome annotations are shown below each panel, distinguishing protein-coding sequences (CDS), ribosomal RNA (rRNA), transfer RNA (tRNA), and non-coding regions. (h–n) Distribution of somatic mtDNA mutations across functional genomic regions in the seven species. Mutation density was calculated as the number of distinct mutation sites per kilobase of analyzable sequence, excluding low-coverage positions. Labels above the bars indicate mutation counts (N) and analyzable region lengths in base pairs (L). (o–u) Heteroplasmy distributions across functional mutation categories in the seven species. Non-zero VAF values were grouped into 0.1-wide bins. Each cell–variant observation was counted once within its corresponding mutation category. The y-axis indicates the percentage of observations within each category falling into each VAF bin. Lines distinguish synonymous, nonsynonymous, rRNA, tRNA, and non-coding variants.

To explore these possibilities, we compared mutation densities across protein-coding sequences (CDS), rRNA, tRNA and non-coding regions, taking into account the length of sequences with sufficient coverage for variant detection (Fig. 2h–n). After excluding sturgeon from this comparison because only 73 bp of its non-coding region met these criteria, the highest and lowest regional mutation densities differed by approximately twofold or less in five of the six remaining species (1.33–1.86-fold), with a 3.09-fold difference in stingray. Interestingly, non-coding regions had the highest mutation density in four species (mouse, chicken, cobra and stingray). This may be partly explained by the greater susceptibility of the D-loop region to replication-associated mutations. However, the relatively small differences in mutation density across genomic regions suggest that selective constraints may not differ substantially among these regions.

While mutation density reflects the number of mutations that have accumulated in different genomic regions, VAF distributions reveal the heteroplasmy levels that these mutations reach within individual cells. If certain types of mutations are subject to stronger selective constraints, they may be less likely to reach high VAFs. We therefore compared the VAF distributions of synonymous, nonsynonymous, rRNA, tRNA and non-coding mutations (Fig. 2o–u). Across all seven species, the largest proportion of mutation observations fell within the lowest VAF interval (0–0.1) in each functional category. Although the proportion of high-VAF observations varied among species and functional categories, no category consistently showed a higher or lower proportion of high-VAF observations across species. Together, the mutation densities and VAF distributions suggest that selective constraints do not differ substantially among functional categories of somatic mtDNA mutations.

Although most mutations were found at low heteroplasmy, some mutations were shared across multiple immune cell types and showed distinct VAF distributions. For example, the nonsynonymous variant 6673C>T in mouse was detected in approximately 36–54% of cells across different immune cell types and reached near-homoplasmy in more than 200 cells (Supplementary Fig. 3a–c). The synonymous variant 4551C>T in stingray was detected in more than 80% of cells in each immune cell type and showed a broad range of intermediate-to-high VAFs (Supplementary Fig. 3d–f). Given the high cellular prevalence of 4551C>T in stingray, it is difficult to determine whether this variant was already present as a heteroplasmic mutation in the oocyte or arose as a somatic mutation during early embryonic development. In contrast, the nonsynonymous variant 15082C>T in cobra was detected in fewer than 20% of cells in each immune cell type and remained at low heteroplasmy in most carrier cells (Supplementary Fig. 3g–i). The presence of these variants across multiple immune cell types suggests that they may have been present before immune cell differentiation. Their differences in cellular prevalence and heteroplasmy may reflect when these mutations arose and how they accumulated during development.

### Somatic mtDNA mutation burden and heteroplasmy patterns suggest variation in genetic drift among vertebrate species

Our previous study inferred an mtDNA genetic bottleneck during human lymphocyte development from patterns of somatic mutation burden and heteroplasmy distributions (Tang et al. 2022). Such a bottleneck accelerates genetic drift, increasing the probability that mutations are lost or reach homoplasmy. We therefore asked whether lymphocytes from other vertebrate species show similar mutational patterns.

The strength of genetic drift depends in part on the number of mtDNA copies transmitted during cell division. We used the fraction of sequencing reads mapped to the mitochondrial genome (mt%) as an estimate of relative per-cell mtDNA copy number. Across the seven vertebrate species, lymphoid cells (B, T, NK and T/NK cells) generally had a higher mt% than monocytes, with mean species-normalized values of 1.17 and 0.83, respectively (Fig. 3a). This difference was significant in human, mouse, rat, sturgeon and stingray. Chicken showed no significant difference, while cobra showed higher mt% in monocytes (Fig. 3b). Comparisons among individual immune cell types revealed a mean mt% ranging from 25.0% to 31.4% across lymphoid cell types, compared with 20.8% in monocytes (Supplementary Fig. 4a,b).

**Figure 3.**
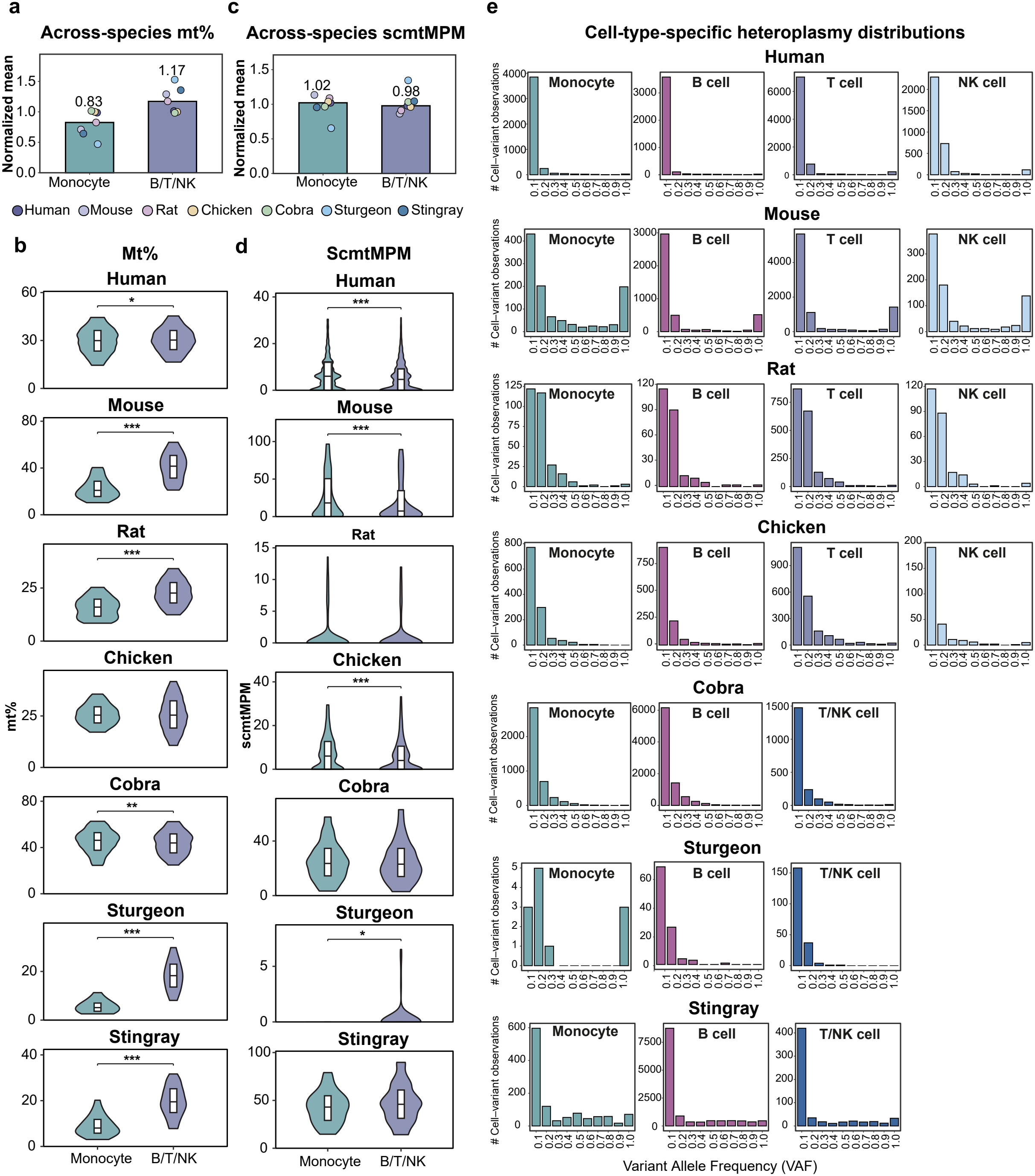
Lineage-resolved mitochondrial read fraction, mutation burden and heteroplasmy spectra. (a, c) Cross-species comparisons of (a) mitochondrial read fraction (mt%) and (c) single-cell mtDNA mutational burden (scmtMPM) in monocytes and lymphoid cells (B, T, NK and T/NK cells). Values were normalized within species; points show individual species and bars show the normalized mean across seven species. (b, d) Violin plots show cell-level distributions of (b) mt% and (d) scmtMPM in monocytes and lymphoid cells within each species. Differences between monocytes and lymphoid cells were assessed using two-sided weighted rank tests. P values were Holm-adjusted across the seven species separately for each metric. * P < 0.05; ** P < 0.01; *** P < 0.001. (e) Cell-type-specific heteroplasmy distributions in the seven species. Histograms show the numbers of cell-variant observations within successive VAF bins for each annotated immune cell type. Only non-zero VAF observations were included.

While mtDNA abundance in mature immune cells may differ from that during their development, somatic mutations may retain signatures of earlier genetic drift. We next quantified single-cell mitochondrial mutations per million bases (scmtMPM), which accounts for differences in sequencing coverage (Methods). Higher scmtMPM values indicate a greater mutational burden per unit of mtDNA sequence. Across the seven species, lymphoid cells and monocytes had similar mean species-normalized scmtMPM values of 0.98 and 1.02, respectively (Fig. 3c). However, lymphoid cells showed a significantly lower mutational burden than monocytes in human, mouse and chicken, whereas the opposite pattern was observed in sturgeon (Fig. 3d). Comparisons among individual immune cell types revealed similar patterns (Supplementary Fig. 4c,d).

Notably, endothermic and ectothermic species showed opposite patterns of mutational burden across immune lineages. All four endothermic species showed lower mean scmtMPM in lymphoid cells than in monocytes, with lymphoid-to-monocyte ratios ranging from 0.761 to 0.958. In rat, the mean scmtMPM was 16.3% lower in lymphoid cells, although the difference was not statistically significant (adjusted P = 0.546), possibly due to the smaller number of mutations detected in this species. In contrast, all three ectothermic species showed higher mean scmtMPM in lymphoid cells, with ratios ranging from 1.070 to 2.055 (Supplementary Fig. 4e). The difference observed in sturgeon may partly reflect its low mtDNA sequencing coverage, particularly in monocytes, which limits mutation detection (Supplementary Fig. 2d).

If accelerated genetic drift contributed to the lower mutational burden in lymphoid cells, we might also expect an enrichment of high-VAF mutations in these cells. This pattern was particularly evident in human T and NK cells, where mutations with VAF > 0.9 accounted for 2.62% and 3.53% of mutation observations, respectively, compared with 0.67% in monocytes and 0.63% in B cells (Fig. 3e). High-VAF observations were also found in other vertebrates, particularly in mouse and stingray. However, mutations carried by large numbers of cells can have a considerable influence on the overall VAF distribution. Indeed, a single mutation accounted for over 98% of the high-VAF observations in each immune cell type in mouse (6673C>T) and over 95% in stingray (4551C>T) (Supplementary Fig. 3c, f).

To reduce the influence of mutations carried by large numbers of cells, we examined heteroplasmy at the level of individual mutations. For each mutation shared between lymphoid cells and monocytes and detected in at least five cells in each lineage, we calculated the proportion of mutation-positive cells with VAF > 0.9. In human, this fraction was higher in lymphoid cells than in monocytes for 42.8% (157/367) of shared mutations. The corresponding proportions were 15.0% (3/20) in mouse and 25.0% (4/16) in rat, compared with 1.4% (1/69) in chicken, 7.6% (8/105) in cobra and 6.1% (2/33) in stingray. No shared mutations in sturgeon met the minimum cell number requirement. Notably, mouse 6673C>T showed a higher fraction of high-VAF observations in lymphoid cells than in monocytes (52.82% versus 42.61%), whereas the opposite pattern was observed for stingray 4551C>T (13.87% versus 17.80%) (Supplementary Fig. 4f).

Among the seven vertebrate species examined, all three mammals showed higher mtDNA abundance and lower mean mutational burden in lymphoid cells than in monocytes. A greater proportion of shared mutations also showed high-VAF enrichment in mammalian lymphoid cells than in those of the non-mammalian species for which this comparison was possible. Although chicken showed a significantly lower mutational burden in lymphoid cells, no significant difference in mtDNA abundance was observed, and high-VAF enrichment was limited to a single shared mutation in this comparison. Together, these findings suggest that the mutational patterns associated with an mtDNA genetic bottleneck previously identified in human lymphocytes may also occur in other mammals.

### Frequency-dependent selection on somatic mtDNA variants

Mutations that impair mitochondrial function may reduce cellular fitness and be subject to purifying selection. To examine whether selective constraints differ across species and immune lineages, we calculated the ratio of nonsynonymous to synonymous substitution rates (dN/dS) in lymphoid cells and monocytes across the seven vertebrate species. Under neutrality, the expected dN/dS is 1. Deviations from this value may indicate selection acting on nonsynonymous variants (Martincorena et al. 2017; Gupta et al. 2026).

Overall, six of the seven species had dN/dS values below 1 in both immune compartments (Fig. 4a). Significantly lower dN/dS values were observed in both lymphoid cells and monocytes in chicken and cobra, as well as in monocytes in stingray. This suggests that the accumulation of nonsynonymous variants may be subject to some degree of selective constraint in these species. In mouse and rat, dN/dS values did not differ significantly from 1. Human was the only species with dN/dS values above 1 in both immune compartments. The relatively elevated ratios may reflect a greater number of cell divisions over the lifespan, allowing the accumulation of more low-frequency nonsynonymous variants that may be subject to weaker purifying selection. The small number of variants detected in sturgeon limited our ability to assess selection in this species. Across the seven species, we found no consistent difference in dN/dS between lymphoid cells and monocytes, suggesting broadly similar selective constraints across immune lineages.

**Figure 4.**
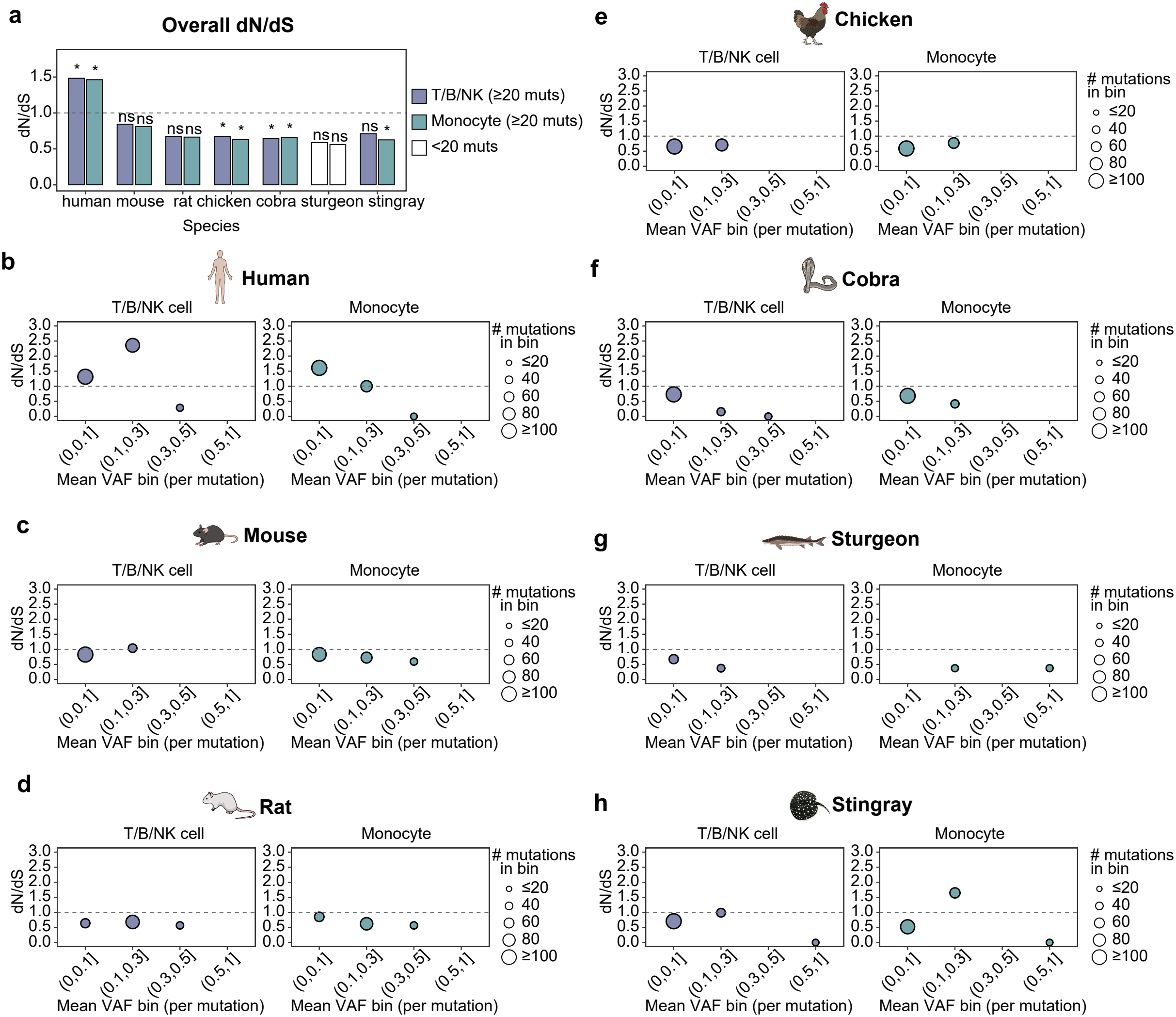
Heteroplasmy-stratified and global dN/dS across vertebrate immune cell types. (a) Global mtDNA dN/dS. Bars represent cell-type–specific estimates per species. Significance was assessed using binomial tests against neutrality; ns, not significant; *P < 0.05; **P < 0.01; ***P < 0.001. (b–h) dN/dS estimates stratified by mean VAF bins in the seven vertebrate species. For each species, lymphoid (T/B/NK; left) and monocyte (right) compartments are shown separately. X-axis, mean VAF bin per mutation; y-axis, dN/dS calculated within each bin. Dot size indicates the number of mutations contributing to each estimate. Dashed line marks neutrality (dN/dS = 1).

As discussed above, most somatic mtDNA mutations are present at low heteroplasmy and may have little effect on mitochondrial function. At higher heteroplasmy, the functional consequences of deleterious variants may become more pronounced, potentially exposing them to selective constraints. When mutations are pooled across heteroplasmy levels, the overall dN/dS estimates may be dominated by the large number of low-VAF mutations. This may mask the effects of selection on mutations at higher heteroplasmy.

We therefore calculated dN/dS ratios for variants within different mean VAF intervals (Fig. 4b–h). In several species, dN/dS tended to decrease with increasing VAF. This pattern was particularly apparent in human, cobra and stingray, where dN/dS values were lower among variants with mean VAFs above 0.3. A similar pattern has recently been reported in human blood (Gupta et al. 2026). Although the small number of variants per species and VAF interval limited statistical power, the overall pattern suggests that nonsynonymous variants may face stronger selective constraints at higher heteroplasmy levels.

Together, our results suggest that selective constraints on mtDNA variants are generally limited but may become slightly stronger with increasing heteroplasmy. Given that most variants are present at low heteroplasmy, this may partly explain the relatively small differences in mutation density and the similar VAF distributions across functional categories of mtDNA variants (Fig. 2h–u).

## Discussion

In this study, we characterized mtDNA variation in peripheral immune cells across seven vertebrate species at single-cell resolution. Despite the considerable evolutionary distances among these species, their mtDNA mutational spectra shared several common features. In contrast, the patterns of mutation accumulation and heteroplasmy varied among species and immune cell types. Our findings suggest that the major sources of mtDNA mutations are broadly conserved across vertebrates, while the processes that shape their accumulation may differ.

The predominance of transitions and the strand asymmetry observed across vertebrate species support spontaneous deamination during mtDNA replication as a major source of mitochondrial mutations (Kennedy et al. 2013; Sanchez-Contreras et al. 2023; Gupta et al. 2026). However, the relative contribution of ROS-associated substitutions varied among species. Human PBMCs showed a much lower proportion of these substitutions than those of the other six vertebrates. This may reflect differences in oxidative damage or in the removal of damaged mtDNA. Notably, the human donor was 47 years old, yet had the lowest proportion of ROS-associated substitutions. A previous study also found that oxidative damage-associated mtDNA mutations did not increase with age in mouse tissues (Sanchez-Contreras et al. 2023). These observations suggest that the accumulation of ROS-associated mutations may not directly reflect the extent of oxidative damage. Further studies are needed to determine how mitochondrial metabolism and the maintenance of mtDNA contribute to these differences.

The large proportion of low-VAF variants may reflect the continuous acquisition of new mutations throughout life. Given the large number of mtDNA copies within a cell, newly acquired mutations are likely to remain at low heteroplasmy for some time. In contrast, mutations that arise early in life have more opportunities to spread through cell proliferation and reach higher heteroplasmy through genetic drift (An et al. 2024; Wang et al. 2025). Thus, the differences in heteroplasmy and cellular prevalence may reflect the history of mutation accumulation rather than differences in selective advantage alone. The relatively similar mutation densities and VAF distributions across functional categories further support the possibility that selection plays a limited role in shaping the overall landscape of mtDNA variation.

The consistent reduction in mean mtDNA mutational burden in lymphoid cells across the four endothermic species suggests that mtDNA mutation accumulation during immune cell development may differ between endotherms and ectotherms. Lymphocytes undergo substantial changes in mitochondrial biogenesis and metabolism during activation and differentiation (van der Windt et al. 2012; O’Neill et al. 2016). Changes in mtDNA copy number during these processes may influence the strength of genetic drift and thereby affect the retention or loss of mutations. The genetic bottleneck previously identified during human lymphocyte development provides an example of how such changes can reshape mtDNA heteroplasmy (Tang et al. 2022). The similar heteroplasmy patterns observed in mouse and rat raise the possibility that this process may be conserved among mammals. Interestingly, although chicken shared the pattern of reduced mutational burden with the three mammals, enrichment of high-VAF mutations was much less evident. This suggests that a reduction in mutational burden may not always arise through the same mechanism. Further studies of mtDNA copy number and heteroplasmy at different stages of immune cell development will help determine whether mitochondrial genetic bottlenecks are a common feature of mammalian lymphocytes.

The multicopy nature of the mitochondrial genome may also influence the selective constraints on mtDNA variants. Despite differences in the metabolic demands of immune cell types, we observed broadly similar patterns of selective constraints in lymphoid cells and monocytes. Interestingly, dN/dS tended to decrease with increasing heteroplasmy in several species. This suggests that heteroplasmy may be an important factor influencing the selective constraints on mtDNA variants. This pattern may relate to the heteroplasmy threshold effect described in mitochondrial diseases (Rossignol et al. 2003; Stewart and Chinnery 2015). Wild-type mtDNA copies may compensate for the functional effects of deleterious mutations at low heteroplasmy. As the proportion of mutant mtDNA increases, this compensation may become less effective, potentially limiting the further accumulation of deleterious variants. A similar relationship between dN/dS and heteroplasmy was observed in human blood (Gupta et al. 2026). Our findings suggest that heteroplasmy-associated selective constraints may be a shared feature of mtDNA evolution across vertebrate immune cells.

Together, our findings suggest that conserved mutational processes can give rise to diverse patterns of mtDNA variation through genetic drift, cell proliferation and selection. Further studies across individuals and developmental stages, combined with deeper mtDNA sequencing and measurements of mitochondrial function, will help establish how these processes interact to maintain mitochondrial genome integrity across species and cell types.

## Methods

### Data sources

We analyzed single-cell Assay for Transposase-Accessible Chromatin sequencing (scATAC-seq) PBMC datasets from seven vertebrate species (human, mouse, rat, chicken, cobra, sturgeon and stingray). Human PBMC scATAC-seq data were obtained from a published dataset (Lareau et al. 2021), and the processed ArchR object (Granja et al. 2021) used in this study was obtained from a previous study (Tang et al. 2022). All non-human datasets were generated in-house.

### NUMTs simulation and blacklist-based reference masking

To mitigate nuclear mitochondrial DNA segments (NUMTs) and recurrent mapping artifacts, we constructed species-specific mitochondrial blacklists and masked reference genomes following the mitoblacklist workflow (https://github.com/caleblareau/mitoblacklist). Briefly, synthetic mitochondrial reads were generated using ART (Huang et al. 2012) and aligned to the full nuclear genome with Bowtie2 (Langmead and Salzberg 2012). Non-mitochondrial alignments were used to define recurrent off-target loci, which were merged with ENCODE blacklist regions (Amemiya et al. 2019) to generate a consolidated BED file. Blacklisted intervals were soft-masked in the nuclear reference using bedtools maskfasta (Quinlan and Hall 2010), and the masked genome was indexed and used to build Cell Ranger ARC references (cellranger-arc mkref, 10x Genomics, v2.0.2) for downstream alignment. All downstream analyses used the same masked reference build.

In parallel, we quantified NUMT-driven false-positive mtDNA calls through simulation. Nuclear sequences corresponding to blacklist/NUMT-homologous regions were extracted (bedtools getfasta), concatenated into a synthetic NUMT contig, and sequenced in silico using ART (paired-end, defined fragment length and target coverage). Simulated reads were aligned to the mitochondrial reference with BWA-MEM (Li 2013), and variants were called using FreeBayes (Garrison and Marth 2012) with stringent mapping-quality, depth, and strand-support filters. Variants reproducibly detected in this NUMT simulation were classified as candidate NUMT-derived artifacts and excluded from downstream mtDNA mutation analyses.

### scATAC-seq preprocessing and cell-type annotation

Raw scATAC-seq FASTQ files were processed with Cell Ranger ATAC v2.1.0 (Satpathy et al. 2019) using cellranger-atac count. For each species, reads were aligned and quantified against the corresponding custom reference built from the NUMT-aware masked genome (generated as described above). Cell Ranger ATAC was run with default parameters except for compute resources (multi-core execution and increased memory), producing the standard filtered peak-barcode matrix and per-cell QC metrics. For *Naja atra* and *Acipenser sinensis*, closely related species’ nuclear reference assemblies (*Naja naja*, Nana_v5, and *Acipenser ruthenus*, GCF_010645085.2, respectively) were used for scATAC-seq alignment and gene activity analysis. Species-specific mitochondrial reference sequences were used for mtDNA analysis.

Downstream analyses were performed in Seurat v4 and Signac (Hao et al. 2021; Stuart et al. 2021). After dimensionality reduction using TF-IDF normalization and latent semantic indexing (LSI), cells were clustered and visualized by UMAP (McInnes et al. 2018). To assign cell identities, gene activity scores were computed from scATAC-seq fragments and used for cross-modality mapping. Predicted labels were assigned based on anchor-weighted projection and subsequently curated. Marker selection was guided by established vertebrate immune cell markers and comparative single-cell studies in reptiles, bony fishes, and cartilaginous fishes (Londono et al. 2020; Matz et al. 2023; Wang et al. 2024; Chen et al. 2025).

For cross-species comparability, annotations were harmonized into five major PBMC lineages: B cell, T cell, NK cell, T/NK cell and monocyte. These lineage labels were used for all downstream mutation and heteroplasmy analyses.

### Mitochondrial read extraction and quality filtering

For each PBMC sample, we used the position-sorted BAM files (possorted_bam.bam) generated by Cell Ranger ATAC as input and processed mitochondrial reads separately for each species-specific library.

We extracted mitochondrial alignments with samtools view (Li et al. 2009), retaining the header and selecting chrM for human or MT for the non-human references. Alignment statistics were assessed using samtools flagstat.

We first retained properly paired reads with a mapping quality score ≥ 40 (samtools view -f 2 -q 40) and excluded unmapped, secondary, supplementary, duplicate and QC-failed reads using -F 3852 (2048+1024+512+256+12). After local realignment, a further filter removed mitochondrial reads with NH > 1 or NM/nM > 2 when these tags were present.

To further ensure high-confidence mitochondrial alignments, reads were filtered based on effective alignment length calculated from the CIGAR string. An in-house AWK script was used to parse the CIGAR field and sum the lengths of alignment operations contributing to reference coverage (M, =, X, D, and N), while soft-clipped (S) and hard-clipped (H) bases were excluded. Only reads with a total effective alignment length of at least 40 bp were retained.

The filtered reads were written to a new BAM file and indexed using samtools index. Alignment statistics after filtering were again summarized with samtools flagstat to evaluate read retention efficiency.

### Local realignment around indels for mitochondrial reads

To improve alignment accuracy around insertion–deletion (indel) regions in mitochondrial reads, local realignment was performed using GATK v3.5 (DePristo et al. 2011) for each species-specific PBMC sample.

Candidate regions requiring realignment were identified using RealignerTargetCreator with the species-specific masked reference. Local realignment was then performed with IndelRealigner, setting -maxReads 5000000 and --filter_bases_not_stored. The realigned mitochondrial BAM files were used for downstream variant calling and quality analyses.

### Single-cell mtDNA variant calling and filtering

Somatic mtDNA variants were called using a customized mgatk-based workflow (Lareau et al. 2021) adapted for scATAC-seq data. Briefly, per-cell base counts were computed across mitochondrial positions, candidate variants were identified, and per-cell heteroplasmy was quantified.

A variant was considered confidently detected in a cell when alternative-allele reads were supported on both strands (alt_fwd ≥ 2 and alt_rev ≥ 2). For downstream analysis, we required a mean mitochondrial depth of at least 10× per cell. Variants were retained if they were confidently detected in at least one cell and at least 3% of cells carrying the variant met the confident detection criteria.

To further control false positives, we applied additional filters to remove:

i. variants showing strong strand bias, which is quantified as:

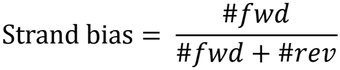

variants with strand bias∈(0.45,0.55) were retained;
ii. (ii) variants located at systematically low-coverage sites, defined as positions with mean reads across all cells ≥ 10 required for inclusion (sites below this threshold were excluded),
iii. (iii) potential NUMT-driven artifacts, using the simulation-derived NUMT artifact list described above, and (iv) putative germline variants, defined as variants with a variance-to-mean ratio (VMR) ≤ 0.01, as calculated by mgatk (Lareau et al. 2021), and confidently detected in more than three cells.

Final outputs included a cell×variant heteroplasmy matrix, a coverage matrix, and a per-variant summary table (including strand counts, coverage metrics, and confident-detection statistics).

### Mutation spectrum and inferred mutational mechanisms

To characterize mutational signatures, all possible single-nucleotide substitutions were enumerated at each mitochondrial position using species-specific reference allele tables generated by mgatk. Substitutions were strand-normalized to a pyrimidine reference context by converting A/G-initiated changes to their reverse complements, yielding six standard classes (C>A/G>T, C>G/G>C, C>T/G>A, T>A/A>T, T>C/A>G, T>G/A>C).

For each species, we computed the relative fraction of each substitution class and visualized them as spectrum bar plots. We calculated (i) the observed proportion of each substitution class among called variants and (ii) the expected proportion based on all possible substitutions genome-wide. Enrichment was quantified as observed-to-expected fold change and visualized together with raw observed frequencies.

To infer mutational mechanisms, substitution classes were grouped into three categories: spontaneous deamination (C>T/G>A and T>C/A>G), ROS-associated damage (C>A/G>T and C>G/G>C), and others (T>A/A>T and T>G/A>C). Mechanistic contributions were derived from fold-change–corrected class enrichment and summarized as pie charts for cross-species comparison.

### Regional annotation and region-level mutation analyses

Mitochondrial genome features were defined from species-specific mitochondrial gene models. For human, chrM transcripts were extracted from the Ensembl (Dyer et al. 2025) ensGene table; for non-human species, mitochondrial GTF files were converted to UCSC (Kent et al. 2002) genePred format using gtfToGenePred (-genePredExt -geneNameAsName2) and formatted for ANNOVAR-compatible annotation. Variant lists were converted to ANNOVAR (Wang et al. 2010) input (chrom, start, end, ref, alt) by parsing the REF>ALT field from the filtered mgatk variant tables and writing one record per retained variant (human chrom=chrM, others=MT). Variants were annotated with table_annovar.pl using the ensGene protocol; for some mitochondrial builds, transcript FASTA files were generated with retrieve_seq_from_fasta.pl and warnings related to non-canonical mitochondrial ORFs were removed to enable downstream processing.

For region-level analyses and plotting, genePred annotations were parsed to classify each genomic interval as protein-coding (CDS), rRNA, or tRNA (based on gene naming patterns). The D-loop was defined as the non-genic remainder of the circular genome (segments before the first gene and after the last gene), and intergenic regions were defined as gaps between adjacent genes.

To quantify regional mutation density, we analyzed cells annotated as T cells, B cells, NK cells, T/NK cells or monocytes and matched their barcodes to species-specific mtDNA coverage records. Each mitochondrial position was assigned to protein-coding (CDS), rRNA, tRNA or non-coding regions using the region annotation described above. For each species and region, N was the number of distinct, unmasked positions with at least one cell–variant observation with VAF > 0 in these cell types. The analyzable length L was the number of positions in the same region that passed the low-coverage mask and had non-zero mtDNA coverage in at least one matched cell. Regional mutation density was calculated as 1,000 × N/L mutated positions per kilobase. Regions with L = 0 were not assigned a density.

### Single-cell VAF computation and visualization

Single-cell variant allele frequencies (VAFs) were calculated by integrating per-variant alternate read counts with the total mitochondrial read depth at the same genomic position in each cell. For every cell-variant pair, VAF was defined as:

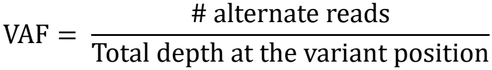

resulting in a cell-by-variant matrix of heteroplasmy values.

For distributional summaries, we included cell–variant observations with VAF > 0 and assigned them to 0.1-wide bins across (0,1]. Each positive cell–variant observation contributed once to the corresponding bin.

We visualized the binned counts across cell types and species. For functional-class VAF spectra, the number of observations in each bin was divided by the total number of positive cell–variant observations in that class. The per-cell VAF table and binned summaries were retained for downstream analyses.

### Quantification and statistical analysis of mitochondrial read proportion

We quantified the mitochondrial read fraction (mt%) per cell from Cell Ranger per-barcode read-pair counts as:

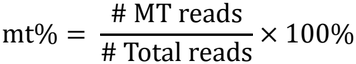

where MT reads denotes reads mapped to the mitochondrial chromosome (chrM/MT) and total reads denotes total uniquely mapped reads.

For the main Figure 3 comparison, we grouped cells into monocytes and lymphoid cells, with available B, T and NK subtypes contributing equal total weight to the lymphoid group. Within each species, we divided the two group means by their average and summarized the seven species using their mean. Differences between the cell-level distributions were assessed with two-sided weighted rank tests; P values were adjusted by the Holm method across the seven species separately for mt% and scmtMPM. In the supplementary cell-type analyses, available subtypes were compared with monocytes using two-sided Wilcoxon rank-sum tests, with Holm adjustment across the 18 species-by-subtype comparisons for each metric.

### Coverage-normalized single-cell mtDNA mutational burden (scmtMPM)

Single-cell mtDNA mutational burden was quantified using the single-cell mitochondrial mutations per million base pairs (scmtMPM) metric (Hsieh et al. 2026). For each cell:

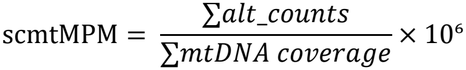

where *∑alt_counts* denotes the total number of alternate-allele reads across retained somatic mtDNA variants in that cell, and *∑mtDNA coverage* denotes the summed sequencing depth across mitochondrial genome positions. Only predefined high-confidence variants were included after positional masking.

For scmtMPM, we used the same monocyte and equal-subtype-weighted lymphoid comparison as for mt%. The main Figure 3 tests used two-sided weighted rank statistics with Holm adjustment across seven species. Supplementary cell-type comparisons used two-sided Wilcoxon rank-sum tests with Holm adjustment across 18 species-by-subtype comparisons per metric. Significance was indicated by *P < 0.05, **P < 0.01 and ***P < 0.001; non-significant supplementary comparisons were labeled ns.

### Background synonymous and nonsynonymous site estimation with PAML

To obtain species-specific expectations for mtDNA coding constraint, we estimated the total numbers of synonymous (S) and nonsynonymous (N) sites across mitochondrial protein-coding genes using PAML/codeml (Yang 2007). For each species, mitochondrial gene models were parsed from GenePred annotations to identify CDS intervals; the CDS nucleotide sequence was extracted from the mtDNA reference, reverse-complemented when on the negative strand, and truncated to a multiple of three. For each CDS, we ran codeml in codon mode (seqtype=1; NSsites=0; model=0) using two identical sequences (sp1/sp2) and a trivial two-tip tree, such that codeml reports the expected S and N site counts for that gene under the specified mitochondrial genetic code (icode=1). Gene-level S and N were summed to yield genome-wide background coding site counts per species, which were used to define the expected N/S ratio.

### dN/dS calculation by VAF bins and genome-wide summaries

Using the coding annotations defined above, we restricted dN/dS analyses to mitochondrial protein-coding SNVs. Variants were classified as synonymous or nonsynonymous based on ANNOVAR exonic annotations (ExonicFunc.ensGene). dN/dS was calculated as:

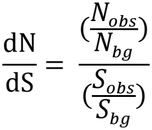

where *N_obs_* and *S_obs_* denote the observed numbers of nonsynonymous and synonymous sites in the bin, and *N_bg_* and *S_bg_* denote species-specific background coding site totals estimated by PAML (see above).

For VAF-stratified analyses, we calculated the mean VAF of each distinct position–REF–ALT variant across positive observations within each immune compartment (lymphoid: B, T, NK or combined T/NK cells; myeloid: monocytes). We counted each variant once per compartment and assigned it to one of four VAF bins: (0,0.1], (0.1,0.3], (0.3,0.5] and (0.5,1]. In the pooled analysis, mean VAF was calculated across all positive observations from both compartments before assigning each variant to a bin. Synonymous and nonsynonymous variants were counted separately within each bin.

For genome-wide summaries, synonymous and nonsynonymous sites were aggregated across all mutations per species and compartment prior to dN/dS calculation.

Deviation from the background expectation was assessed using an exact binomial test on the number of nonsynonymous sites among total coding sites. Under the null hypothesis of neutrality, the probability that a coding mutation is nonsynonymous equals the background proportion:

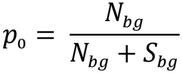

We tested whether the observed number of nonsynonymous sites (N_obs) among the total number of coding sites (N_obs + S_obs) deviated from this expectation using a two-sided exact binomial test:

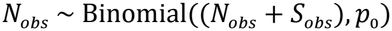

The exact binomial-test P values assess deviation of the observed nonsynonymous proportion from the background expectation (dN/dS = 1); significance was displayed as *P < 0.05, **P < 0.01, ***P < 0.001 or ns. For the VAF-stratified analysis, we also calculated 95% Clopper–Pearson intervals for the nonsynonymous proportion and transformed them to dN/dS intervals. We tested trends across the four VAF bins using a binomial regression of nonsynonymous and synonymous counts on bin midpoint, with Benjamini–Hochberg adjustment across seven species within each pooled or lineage-specific analysis. Empty bins and bins with no synonymous variants were not assigned finite dN/dS estimates.

## Supporting information

Supplementary Table 1: Sample and sequencing information

Supplementary Table 2: Immune cell annotation markers

Supplementary Table 3: Somatic mtDNA mutation list

## Data availability

The human single-cell ATAC-seq dataset analyzed in this study was obtained from a previous study (Lareau et al. 2021) and is available at GSE148508 from the GEO database. The single-cell ATAC-seq datasets generated for the other six vertebrate species are associated with BioProject accession number PRJCA081612 at the National Genomics Data Center (NGDC).

## Code availability

The code used for the bioinformatic and statistical analyses in this study is available at https://github.com/liym0758/mtDNA_somatic_mutation.

## Acknowledgements

We thank the members of the Xu lab for their constructive comments and suggestions on the manuscript. We also acknowledge the support of the Guangdong Provincial Key Laboratory of Synthetic Genomics (2023B1212060054) and the Shenzhen Key Laboratory of Synthetic Genomics (SYSPG20241211173920047). This work was supported by the National Natural Science Foundation of China (32293190, 32293191 and 32470648 to J.X.), the National Key R&D Program of China (2021YFA1102500 and 2021YFA1102100 to J.X.), the Guangdong Basic and Applied Basic Research Foundation (2024A1515011285 to J.X.), and the Shenzhen Medical Research Fund (D2501009 to J.X.).

## Author contributions

J.X. acquired funding and supervised the project. Y.H.L. and D.Z. collected the samples and prepared the single-cell libraries. Y.H.L. assisted with BAM file processing and filtering. Y.M.L. performed bioinformatic and statistical analyses, including data processing, quality control, cell-type annotation, mtDNA variant calling and downstream comparative analyses. J.X., Y.M.L. and Y.H.L. drafted and edited the manuscript with input from all authors. All authors read and approved the final manuscript.

## Competing interests

The authors declare no competing interests.

---

**Supplementary Figure 1.**
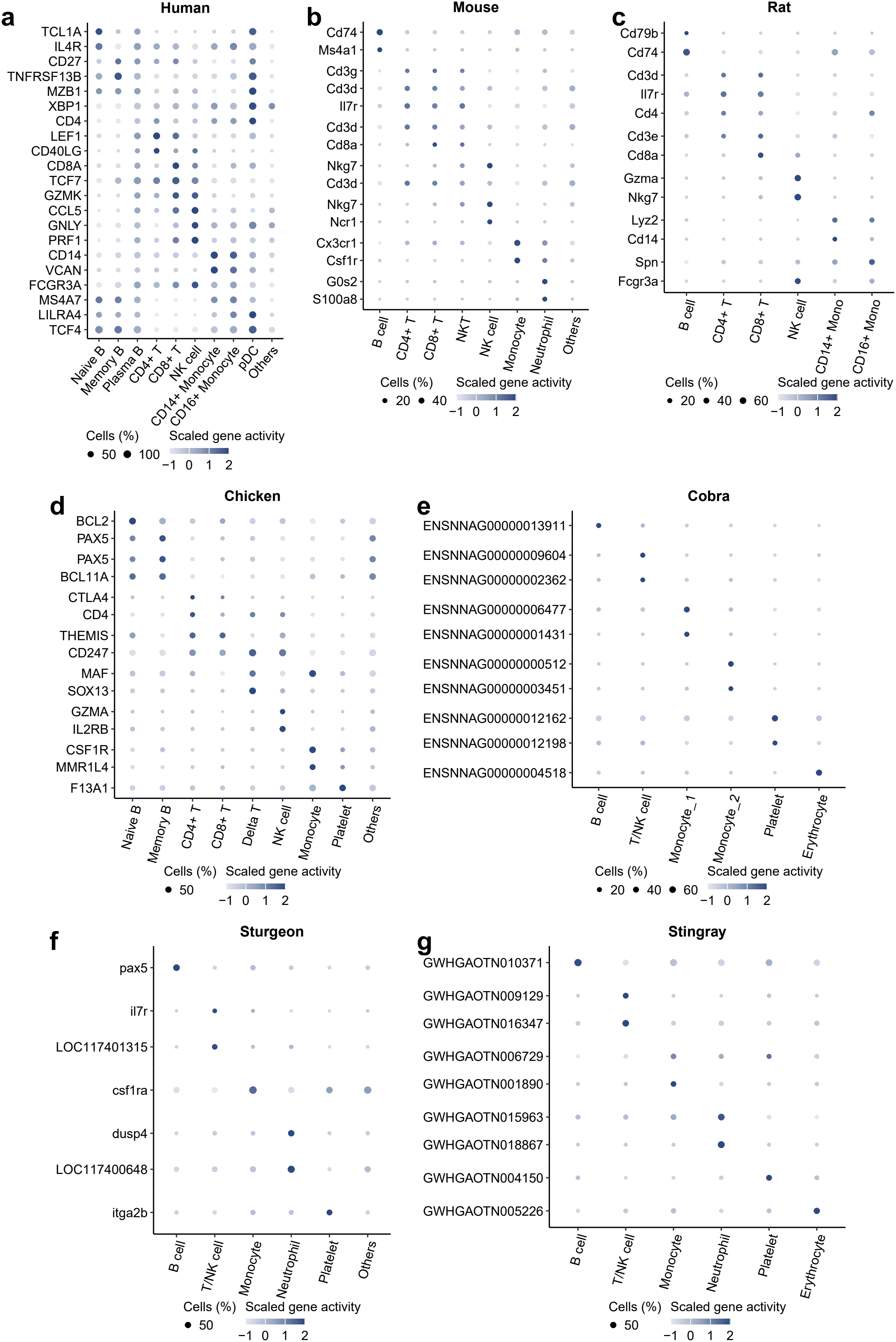
Gene activity profiles supporting immune cell annotations across seven vertebrate species. (a–g) Dot plots showing ATAC-seq-derived gene activity scores for selected cell-type markers in the seven species. Rows represent marker genes or gene identifiers, and columns represent annotated cell populations. Dot size indicates the percentage of cells with detectable gene activity, while color represents the within-species scaled mean gene activity score. Gene symbols or original gene identifiers are shown according to the reference annotations used for each species.

**Supplementary Figure 2.**
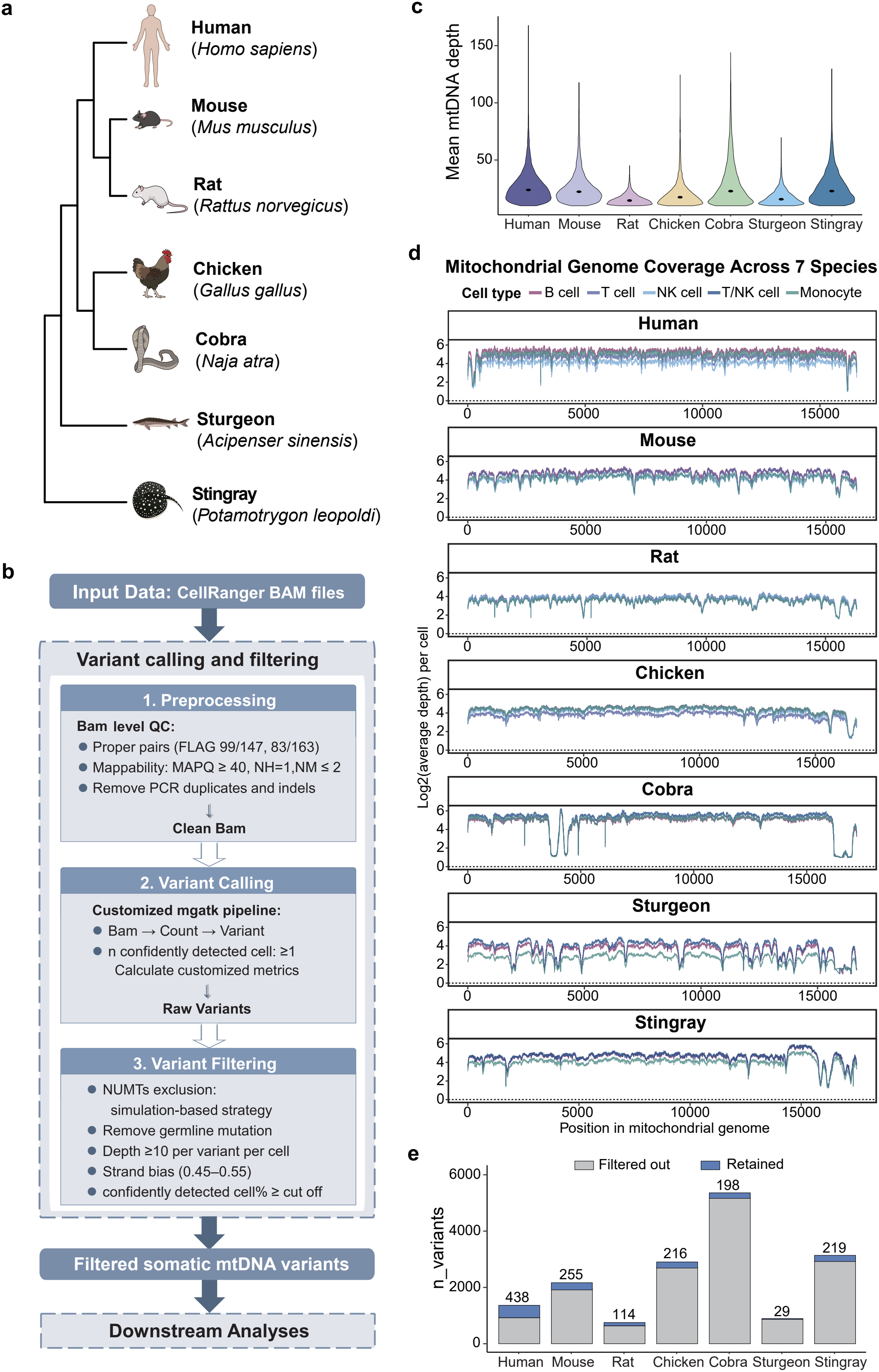
Phylogenetic relationships, mtDNA variant calling and quality control across seven vertebrate species. (a) Schematic phylogenetic relationships of the seven vertebrate species included in this study, spanning mammals, birds, reptiles, ray-finned fishes and cartilaginous fishes. (b) Overview of the mitochondrial variant calling and filtering pipeline. Mitochondrial reads were extracted from single-cell ATAC-seq alignment files and subjected to alignment quality control before variant calling using a customized mgatk-based pipeline. Candidate variants were subsequently filtered based on sequencing depth, strand balance, confident cell-level detection, potential nuclear mitochondrial DNA segments (NUMTs), and germline variation. (c) Distribution of mean mitochondrial sequencing depth per cell across datasets. (d) Mitochondrial genome coverage profiles stratified by immune cell type for each species. Lines represent the log₂-transformed average sequencing depth per cell at each mitochondrial genomic position. Colors indicate different immune cell types. (e) Numbers of mtDNA variants before and after quality filtering in each species. Gray bars represent filtered-out variants, and blue bars represent retained variants. The number of retained variants is indicated above each bar.

**Supplementary Figure 3.**
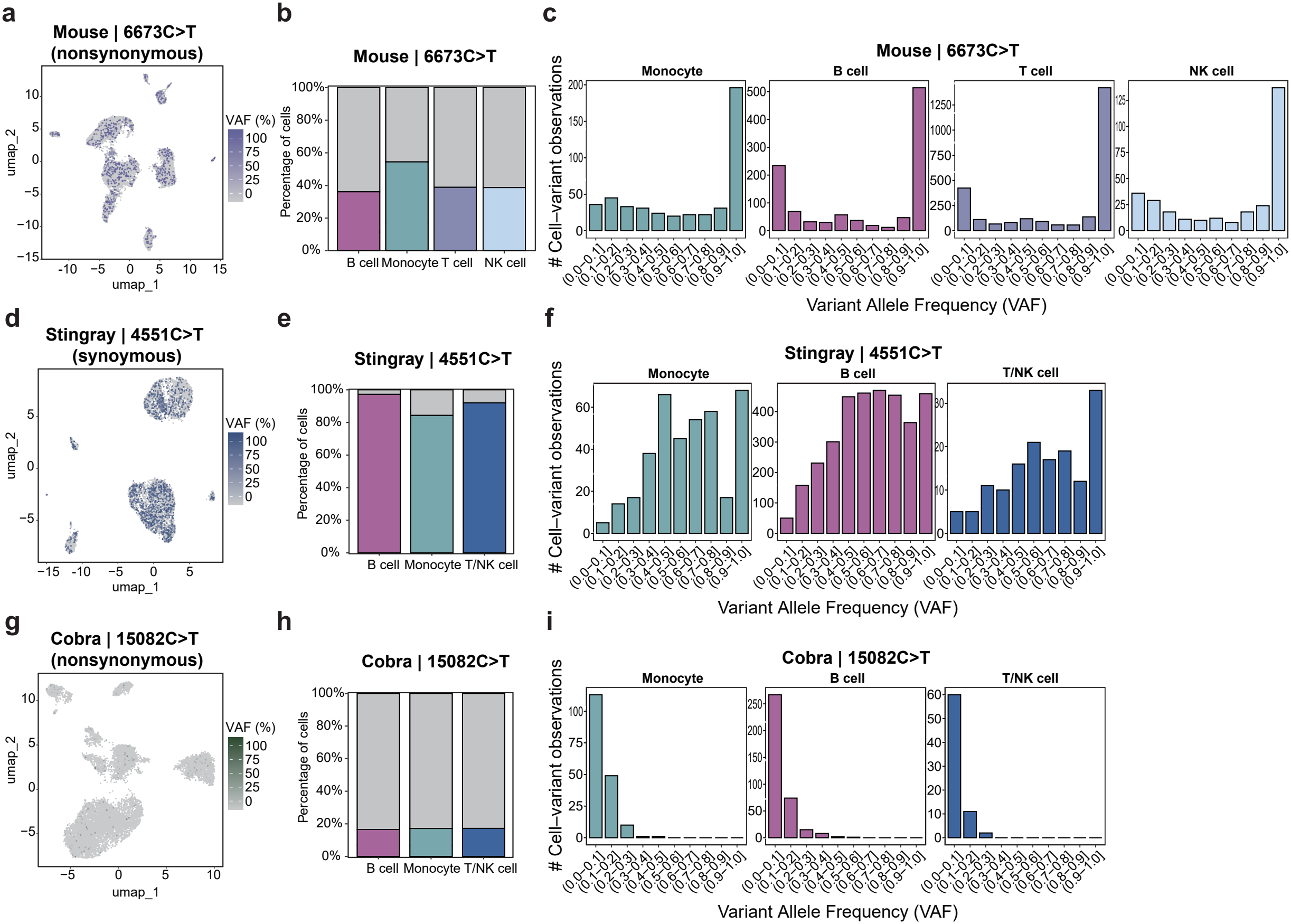
Representative somatic mtDNA mutations with distinct heteroplasmy patterns. (a–c) Nonsynonymous mutation 6673C>T in mouse. (d–f) Synonymous mutation 4551C>T in stingray. (g–i) Nonsynonymous mutation 15082C>T in cobra. (a, d, g) UMAP embeddings showing the distribution of each mutation across single cells. Cells are colored according to their VAF. (b, e, h) Stacked bar plots showing the proportion of cells carrying each mutation within the indicated immune cell types. Colored segments represent mutation-positive cells, while gray segments represent cells without detected mutations. (c, f, i) VAF distributions of mutation-positive cells across immune cell types. Histograms show the number of cells within successive VAF bins. Only non-zero VAF values were included.

**Supplementary Figure 4.**
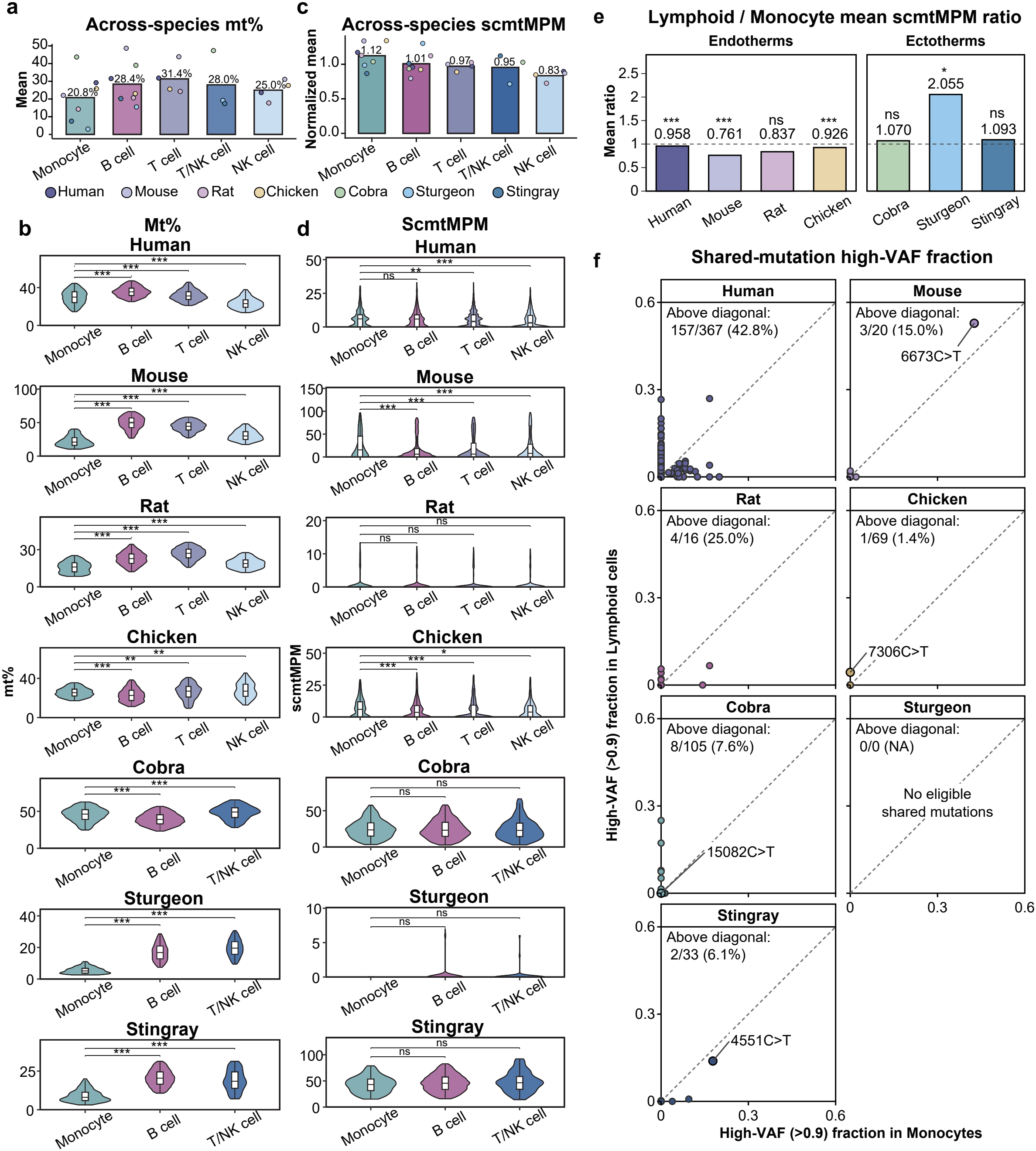
Cell-type-specific mitochondrial read fraction, mutational burden and high-VAF enrichment across vertebrate species. (a, c) Cross-species comparisons of (a) mitochondrial read fraction (mt%) and (c) relative single-cell mtDNA mutational burden (scmtMPM) across monocytes, B cells, T cells, T/NK cells and NK cells. Values were normalized within species; points show individual species and bars show the mean or normalized mean across seven species. (b, d) Violin plots with embedded boxplots show distributions of (b) mt% and (d) scmtMPM across immune cell types within each species. Each cell type was compared with monocytes using two-sided Wilcoxon rank-sum tests. P values were Holm-adjusted across the 18 species-by-cell-type comparisons separately for mt% and scmtMPM. ns, not significant; * P < 0.05; ** P < 0.01; *** P < 0.001. (e) Ratios of mean scmtMPM in lymphoid cells to monocytes across the seven vertebrate species. The dashed horizontal line indicates a ratio of 1. (f) Comparison of high-VAF fractions between lymphoid cells and monocytes for shared mtDNA mutations. Each dot represents a mutation detected in at least five cells in each lineage. The x- and y-axes indicate the proportions of mutation-positive cells with VAF > 0.9 in monocytes and lymphoid cells, respectively. The dashed diagonal line indicates equal proportions between the two lineages. The number and percentage of mutations above the diagonal are indicated for each species.

## Supplementary Tables 1–3

Supplementary Table 1: Sample and sequencing information.

Supplementary Table 2: Immune cell annotation markers.

Supplementary Table 3: Somatic mtDNA mutation list.

## Notes

https://www.ncbi.nlm.nih.gov/geo/query/acc.cgi?acc=GSE148508

https://github.com/liym0758/mtDNA_somatic_mutation

### Competing Interest Statement

The authors have declared no competing interest.

